# A Dual-Process Account of AI Art Evaluation: Visual Fluency Overrides the Cognitive Appreciation of Humanness

**DOI:** 10.64898/2026.11.30.770397

**Authors:** Sora Ninomiya, João M. M. Linhares, Sérgio M. C. Nascimento, Shigeki Nakauchi

## Abstract

As generative artificial intelligence (AI) enters art, a domain long regarded as uniquely human, observers often exhibit an “anti-AI bias” devaluing machine-made creations. Paradoxically, when origin labels are hidden, this preference often reverses. To uncover how the intrinsic visual properties of AI-generated art interact with subjective perceptions of “humanness,” we disentangled these competing drivers of aesthetic preference under two experiments with blind conditions. Experiment 1, employing a two-alternative forced-choice paradigm, revealed a profound behavioral divergence: While participants successfully identified genuine human-made paintings, their aesthetic preferences overwhelmingly favored those generated by AI. To overcome the confounds of forced-choice comparisons and determine if this AI preference exists independently of perceived humanness, Experiment 2 parametrically matched AI and human artworks on this subjective humanness. Linear Mixed-Effects Modeling revealed a dual-process mechanism: Although observers preferred paintings they perceived as more human-made, AI-generated paintings maintained a significant, independent aesthetic advantage. Crucially, because this AI preference persisted even when the artworks were visually indistinguishable in terms of humanness, it demonstrates that the specific features used to detect AI origins in Experiment 1 are not the direct cause of its appeal. This inherent visual preference indicates that the established anti-AI bias is not driven by visual features but is strictly a top-down cognitive construct triggered by explicit labels. Mechanistically, generative algorithms act as statistical extractors yielding highly fluent, prototypical stimuli. Consequently, while the human mind conceptually cherishes the “perceptual frictions” indicative of the human touch, the visual system is independently captivated by the optimized processing fluency of algorithmic averageness. Ultimately, this intrinsic visual appeal consistently overrides our cognitive biases against machine-made art.

**Significance Statement:** As artificial intelligence (AI) increasingly synthesizes human-like art, society often reacts with a cognitive “anti-AI bias,” devaluing machine-made creations. Our research uncovers a striking paradox: When observers evaluate art without knowing its origin, their aesthetic preferences overwhelmingly favor AI-generated images, regardless of their ability to detect human authorship or the perceived “humanness” of the artworks. By parametrically matching the subjective “humanness” of artworks, we demonstrate that this AI preference persists independently of how “human” an image appears, revealing a fundamental dual-process conflict between cognition and perception. These findings suggest that while the human mind appears to consciously value the perceived effort and physical imperfections associated with human art, the visual system is independently captivated by AI-generated images—a preference that may stem from the optimized, prototypical beauty created by AI’s statistical averaging. Ultimately, this indicates that the inherent visual appeal of generative algorithms can consistently override our cognitive prejudices against machines.

## INTRODUCTION

The rapid evolution of generative artificial intelligence (AI), particularly Diffusion Models and Generative Adversarial Networks, has fundamentally transformed the creation and consumption of visual media. Platforms such as DALL-E, Midjourney, and Stable Diffusion can synthesize complex, aesthetically sophisticated images after being trained on vast collections of images, including human artwork. Human artworks share characteristic image statistics and structural regularities [1,2], and from a visual science perspective, these models can be viewed as statistical models that learn these regularities and generate new images consistent with them. This technological milestone poses a profound challenge to vision science and cognitive psychology: How does the human visual system discriminate between genuine human creation and algorithmic synthesis, and how do these distinct origins influence aesthetic preference? Historically, research on the perception of AI-generated art has revealed a pronounced top-down cognitive bias. Studies have repeatedly demonstrated an “anti-AI bias,” wherein human observers devalue the aesthetic merit of an artwork once it is explicitly labeled as computer-generated [3,4]. This devaluation is often attributed to the perceived absence of human intentionality and emotion [5]. According to the effort heuristic [6], humans inherently link the quality and value of an object to the perceived time and effort required to produce it. Because AI generates images almost instantaneously, explicit knowledge of an AI origin triggers a cognitive devaluation, overshadowing the bottom-up visual characteristics of the image [7]. However, this negative bias is not universally observed; some evidence suggests that AI authorship attribution does not inherently degrade the evaluation of an artwork’s aesthetic value [8]. This inconsistency highlights the need to isolate intrinsic visual appeal from explicit cognitive labels. Indeed, recent studies demonstrate that in blind two-alternative forced-choice (2AFC) tasks, viewers consistently favor AI-created over human-authored artworks [9]. Interestingly, it has been reported that the AI artworks easily detected as artificial are also the most preferred, suggesting a potential link between the features used for identification and aesthetic appeal [9]. However, such forced-choice paradigms leave a critical confound unresolved: It remains unclear whether this AI preference arises simply because AI models inadvertently generate images that look more human than actual human artworks or whether AI possesses a distinct, independent visual appeal. Uncovering the true mechanism behind this preference requires explicitly quantifying these top-down cognitive attributions and evaluating them against aesthetic preference using the same stimuli and observers.

To address this theoretical gap, we must consider what drives aesthetic appeal independently of perceived humanness. One potential explanation for this preference lies in processing fluency: Stimuli that are easily processed by the visual system are perceived as more aesthetically pleasing [10]. Because generative models learn the statistical distribution of their training images, and their sampling procedures tend to favor high-probability regions of that distribution, their outputs may lie closer to the statistical prototype of a given category than that of individual human-made works. This aligns with the well-documented Averageness Effect [11,12], which demonstrates that mathematically averaged stimuli are consistently rated as more attractive based on their high prototypicality and ease of cognitive processing.

This points to an intriguing contrast in aesthetic processing. Deviations from visual regularity may reduce processing fluency and thereby diminish aesthetic appeal. However, those same deviations could also be valued as markers of human effort and intentionality [5,6], which are the distinctive qualities that convey the “human touch.” Recent theoretical models emphasize this tension, suggesting that such top-down directional goals, like the desire to validate human effort, can interact with or even override bottom-up processing fluency [13]. Following this logic, it is highly plausible that aesthetic judgments will naturally favor genuine human-made art if the human visual system can perceptually detect these deviations without explicit labels. However, the observed preference for AI art under blind conditions suggests that this expectation does not hold, raising the question of how perceived humanness and intrinsic visual appeal jointly shape aesthetic preference.

To comprehensively untangle this complex interplay and explicitly address the methodological limitations of prior forced-choice studies, this study employs a two-study framework (Figure 1). Experiment 1 uses a 2AFC paradigm (Figure 1A) under blind conditions to compare the perceptual ability to detect human authorship (Identification Task) with the intuitive evaluation of aesthetic preference (Preference Task). This allows for an examination of whether aesthetic preference follows the same direction as the identification of human authorship, aiming to replicate the paradoxical findings of prior research [9]. Because perceived humanness and actual origin naturally covary under blind 2AFC design, equating the subjective “humanness” between AI-generated and human-made paintings is essential to isolate the true driver of aesthetic preference. To directly address this confound, Experiment 2 introduces a single-stimulus evaluation paradigm (Figure 1B) using a rigorously controlled stimulus set (see Figure 2) where perceived humanness is matched across both origins. Crucially, matching these ratings allows us to test whether the observed preference for AI-generated art persists even when the artworks are indistinguishable in terms of perceived humanness. If AI-generated art maintains an aesthetic advantage under these matched conditions, it would demonstrate that the features used to detect AI origins are not the direct, sole cause of the preference, pointing instead to a different driver. By applying Linear Mixed-Effects Modeling (LMM) to this design, we aimed to statistically isolate the effect of perceived humanness from the effect of actual origin, thereby clarifying whether AI-generated art holds an aesthetic advantage independent of perceived humanness. Ultimately, we hypothesize a dual-process mechanism wherein perceived humanness positively contributes to aesthetic preference—reflecting a lingering cognitive appreciation for human effort—whereas the intrinsic visual fluency of AI provides a distinct, parallel advantage that independently drives overall preference.

**Figure 1.**
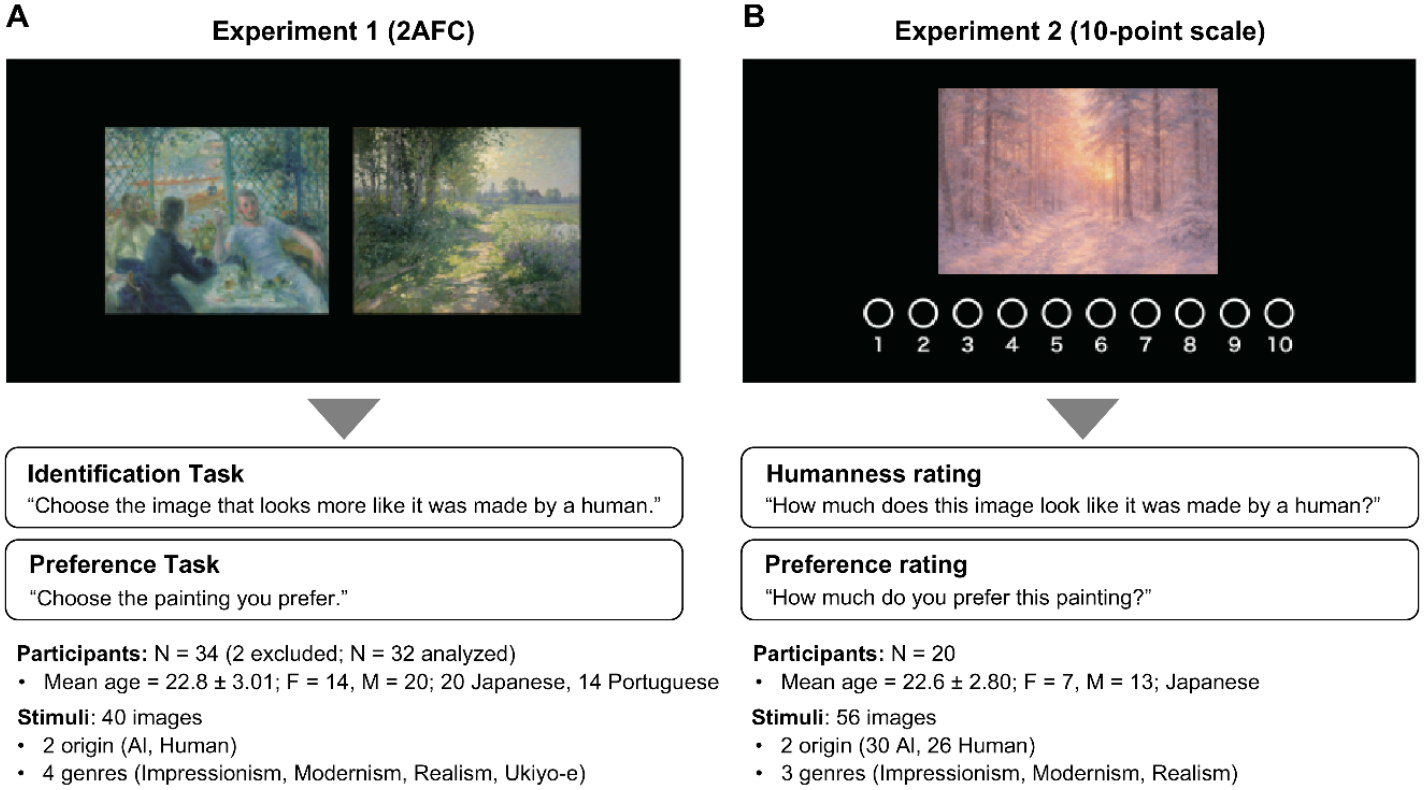
Overview of the experimental design. (A) Experiment 1 used a two-alternative forced-choice (2AFC) paradigm where participants evaluated paired AI-generated and human-made paintings in two separate blocks: identifying the human-made painting and selecting the more aesthetically pleasing one. (B) Experiment 2 used a single-stimulus parametric evaluation paradigm. Participants rated the perceived humanness and aesthetic preference independently for rigorously matched individual paintings.

**Figure 2.**
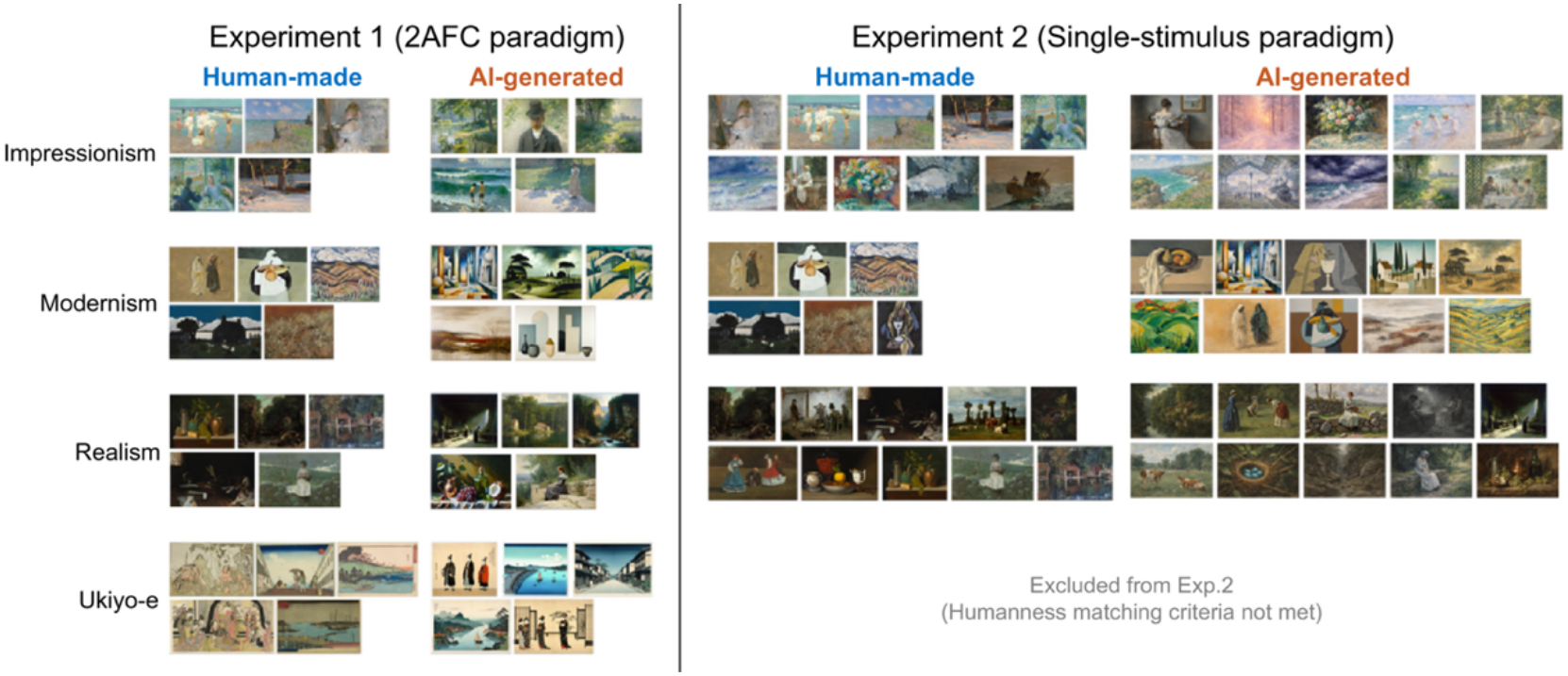
Visual stimuli used in the experiments. The stimulus set comprised genuine human-made and AI-generated paintings across multiple artistic genres. For Experiment 1 (left panel), stimuli included Impressionism, Modernism, Realism, and Ukiyo-e. For Experiment 2 (right panel), AI-generated paintings were selected via a simulated annealing algorithm to ensure their subjective “humanness” scores statistically matched those of the human-made paintings. Ukiyo-e was excluded from Experiment 2 because the AI-generated variants could not adequately match the high humanness scores of the human-made originals. Theoretically, this rigorous matching procedure isolated the intrinsic visual appeal of AI from the confounding cognitive effects of perceived humanness. However, because the Ukiyo-e genre was excluded to achieve this statistical balance, it should be noted that the present findings may be limited to the specific artworks and artistic genres tested here.

## RESULTS

### Experiment 1: Divergence between Identification and Preference

Figure 3A shows the selection ratio of human-made paintings from a pair of human-made and AI-generated paintings in both Identification and Preference tasks. To account for the repeated-measures structure of our design, data were analyzed using a Generalized Linear Mixed Model (GLMM) (see Statistical Analysis for full model specifications).

**Figure 3.**
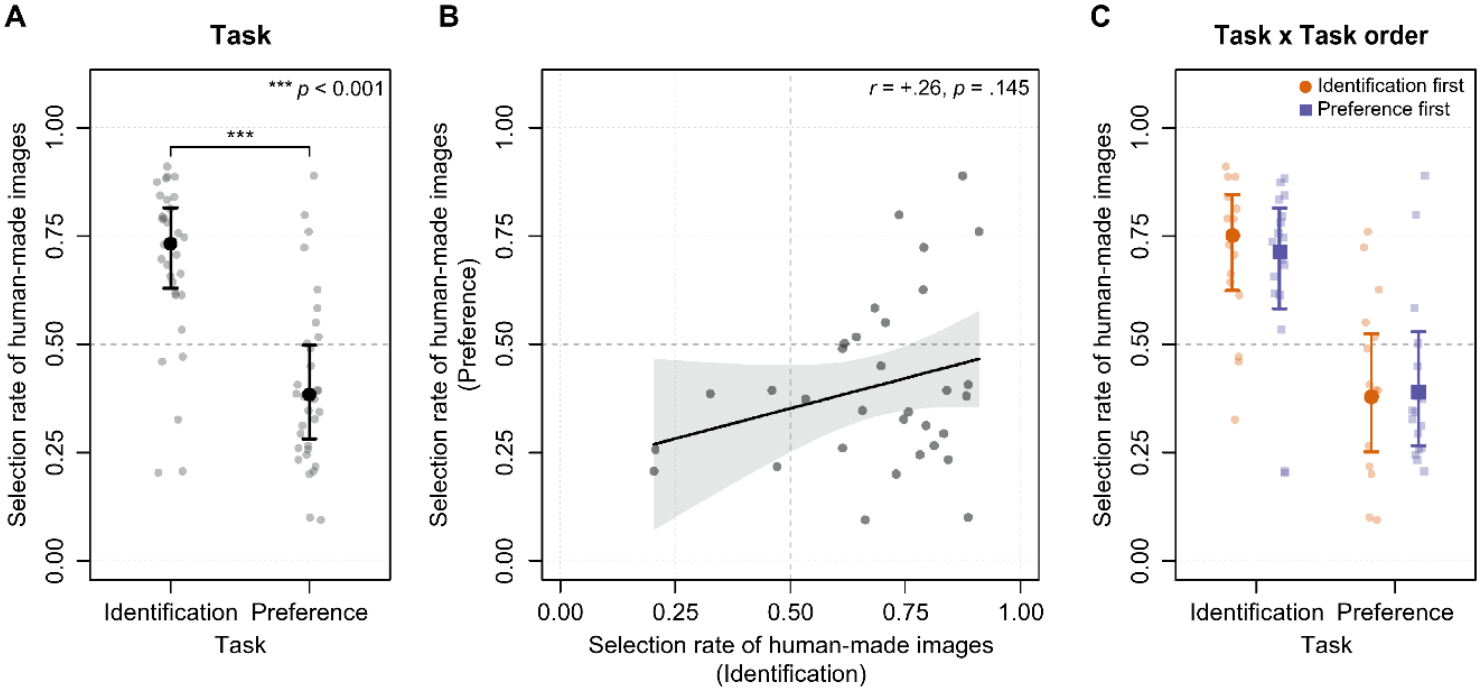
Results of Experiment 1: Divergence between identification and preference. (A) Estimated probabilities of selecting human-made paintings in the Identification and Preference tasks. While participants successfully identified human-made paintings above chance (dashed line at 0.50), their aesthetic preference significantly favored AI-generated paintings. (B) Scatter plot illustrating the relationship between the selection rates of human-made paintings in the Identification and Preference tasks across participants. No significant correlation was observed (*r* = +.26, *p* = .145), indicating that individual sensitivity to human authorship does not systematically predict aesthetic preference. While 18 of 32 participants cluster in the bottom-right quadrant (high identification, low preference for human-made paintings), a subset (9 of 32) in the top-right quadrant shows both high identification accuracy and a concurrent preference for human-made paintings. (C) Estimated probabilities of selecting human-made paintings in each task separated by task order, indicating no significant difference between task orders. In (A) and (C), large symbols and error bars represent Generalized Linear Mixed Model-estimated probabilities and 95% confidence intervals, and small dots represent participant-wise mean choice ratios.

The analysis revealed a significant divergence between identification performance and aesthetic preference (difference in log-odds, Preference – Identification = −1.48, *SE* = 0.28, *z* = −5.19, *p* < .001). In the Identification Task (Figure 3A left), the probability of selecting human-made paintings was significantly above the chance level of 0.5 (estimated probability = 0.732, 95% CI [0.629, 0.815], *z* = 4.13, Holm-corrected *p* < .001). Conversely, in the Preference Task (Figure 3A right), the probability of selecting human-made paintings was significantly below chance (estimated probability = 0.384, 95% CI [0.282, 0.497], *z* = −2.01, Holm-corrected *p* = .045). This demonstrates that even when observers successfully detected the visual markers of human authorship, this perceptual recognition did not translate into an aesthetic preference. Instead, their aesthetic evaluations favored the AI-generated images. Behavioral divergence is consistent with the recent findings of van Hees et al. [9], confirming that observers in blind conditions prefer AI-generated art even when they possess the perceptual ability to detect its artificial origin.

To examine the influence of cultural background on these cognitive and aesthetic judgments, we further analyzed the effect of participant nationality (Japanese vs. Portuguese). Although a task × nationality interaction emerged (*b* = −0.84, 95% CI [−1.67, −0.01], *z* = −1.98, *p* = .048), primarily reflecting slightly higher identification accuracy among Portuguese participants, post-hoc comparisons revealed no significant differences between the two nationalities within either task (Identification: Holm-corrected *p* = .086; Preference: Holm-corrected *p* = .689). This indicates that the fundamental behavioral divergence between identification and preference was maintained across both groups, without sufficient evidence to claim a cultural difference. Furthermore, we examined whether individual ability to detect human authorship inversely predicted aesthetic preference for human-made art. A participant-level scatter plot comparing selection rates in both tasks (Figure 3B) revealed no significant correlation (*r* = +.26, *p* = .145).

Although 18 of 32 participants populated the bottom-right quadrant—successfully identifying human-made paintings while aesthetically preferring AI-generated ones—a lower identification rate did not systematically yield a higher preference for AI. Notably, a subset of participants (9 of 32; top-right quadrant) successfully identified human-made paintings and concurrently preferred them, suggesting individual differences in top-down aesthetic valuation. Finally, task order did not significantly affect the choice of human-made paintings in the Preference Task (difference in log-odds, Preference first – Identification first = 0.05, *SE* = 0.36, *z* = 0.13, Holm-corrected *p* > .99; Figure 3C), nor did it interact with Task (*z* = 0.57, *p* = .572), suggesting that the preference for AI-generated art was not driven by knowledge acquired during the identification task.

### Experiment 2: Parametric Evaluation of Humanness and Preference

In Experiment 2, we used a single-stimulus paradigm to test whether the AI preference observed in Experiment 1 persisted when the subjective perception of “humanness” was matched. To statistically confirm this, an LMM was fitted to the humanness ratings. The estimated difference in perceived humanness between AI-generated and human-made paintings was small and not statistically significant (*b* = −0.268, 95% CI [−0.72, 0.18], *t*(35.8) = −1.20, *p* = .237; Figure 4A). This indicates that we did not detect a reliable difference in perceived humanness between the two origins, making them sufficiently comparable for our subsequent analyses.

**Figure 4.**
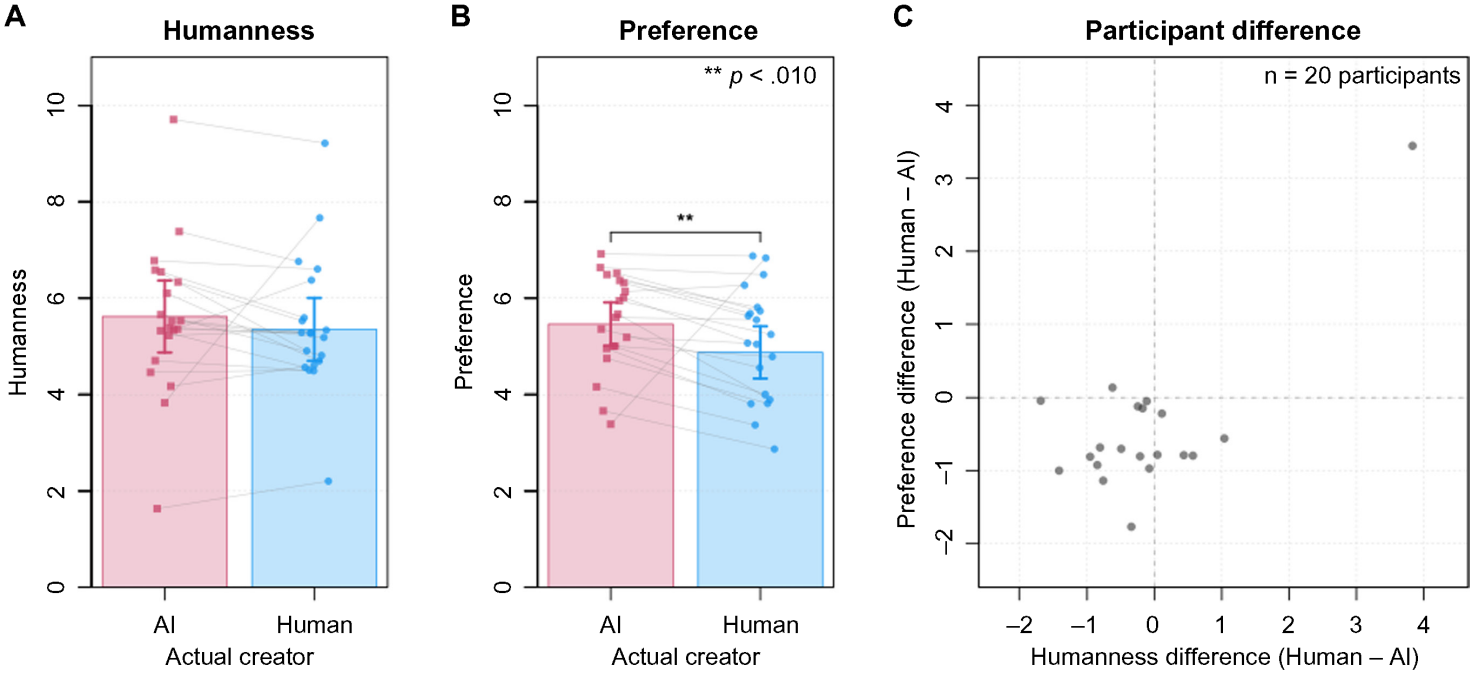
Results of Experiment 2: Parametric evaluation of humanness and aesthetic preference. (A) Estimated perceived humanness ratings for AI-generated and human-made paintings. Perceived humanness did not differ significantly between origins. (B) Estimated aesthetic preference ratings for the same paintings at the mean level of perceived humanness. Participants significantly preferred AI-generated paintings over human-made ones, even with perceived humanness matched. In (A) and (B), bar heights and error bars represent Linear Mixed-Effects Modeling-estimated marginal means and 95% confidence intervals, individual dots represent participant-wise means, and thin gray lines connect the ratings of individual participants across origins. (C) Scatter plot illustrating the relationship between the participant-level difference in humanness ratings (Human minus AI) and the difference in aesthetic preference (Human minus AI). Each dot represents one participant. The majority of participants fall below the horizontal zero-line, indicating a consistent preference for AI-generated art irrespective of individual sensitivity to humanness. A single outlier in the top-right quadrant demonstrates both a strong sensitivity to human authorship and a strong concurrent preference for it. Re-analysis excluding this outlier confirmed that the main statistical conclusions remained highly robust.

To isolate the distinct contributions of perceived humanness and actual origin on aesthetic appeal, preference ratings were also analyzed using an LMM. The analysis revealed two critical main effects. First, stimulus-level humanness positively predicted aesthetic preference (*b* = 0.655, *t*(50.3) = 3.74, *p* < .001), indicating that regardless of the actual creator, images perceived as having more “human-like” qualities were generally preferred. Second, and crucially, there was a significant main effect of origin: Even after statistically controlling for the positive effect of perceived humanness, human-made paintings were significantly less preferred than AI-generated paintings at the mean level of perceived humanness (*b* = −0.588, *t*(49.1) = −3.23, *p* = .002; Figure 4B).

To further visualize individual variations in this dual-process dynamic, we plotted the participant-level differences in humanness ratings against the differences in aesthetic preference (Human minus AI; Figure 4C). The vast majority of participants fell below the horizontal zero-line, confirming a robust aesthetic preference for AI-generated paintings regardless of whether they perceived the human-made counterparts as more human. Notably, one distinct participant located in the top-right quadrant strongly perceived human-made paintings as more human and concurrently preferred them. This underscores the presence of individual differences, echoing the behavioral variations observed in Experiment 1, where a subset of participants’ aesthetic evaluations aligned with their top-down recognition of human authorship. To ensure that our main findings were not driven by this extreme observation, we re-ran all linear mixed-effects models and post-hoc analyses excluding this participant (*N* = 19). The statistical conclusions remained virtually identical: Perceived humanness did not differ significantly between origins (*p* = .116), AI-generated paintings maintained a significant aesthetic advantage (*p* = .002), and perceived humanness positively predicted preference (*p* < .001) with no significant origin-by-humanness interaction (*p* = .185). This confirms that the observed dual-process mechanism was highly robust across the general sample.

Importantly, we found no evidence of a significant interaction between perceived humanness and actual origin (*b* = −0.308, 95% CI [−0.76, 0.14], *t*(50.2) = −1.38, *p* = .173; Figure 5). This indicates that the preference for AI-generated paintings was maintained across the observed range of perceived humanness, without making claims about independent cognitive or bottom-up mechanisms. Block order effects (humanness first vs. preference first) were examined by computing participant-level indices and comparing them between the two order groups using Welch’s t-tests. Neither the preference-humanness slope (*t*(14.4) = 0.79, Holm-corrected *p* = .889) nor the origin effect on humanness ratings (*t*(13.6) = 0.79, Holm-corrected *p* = .889) differed significantly between groups.

**Figure 5.**
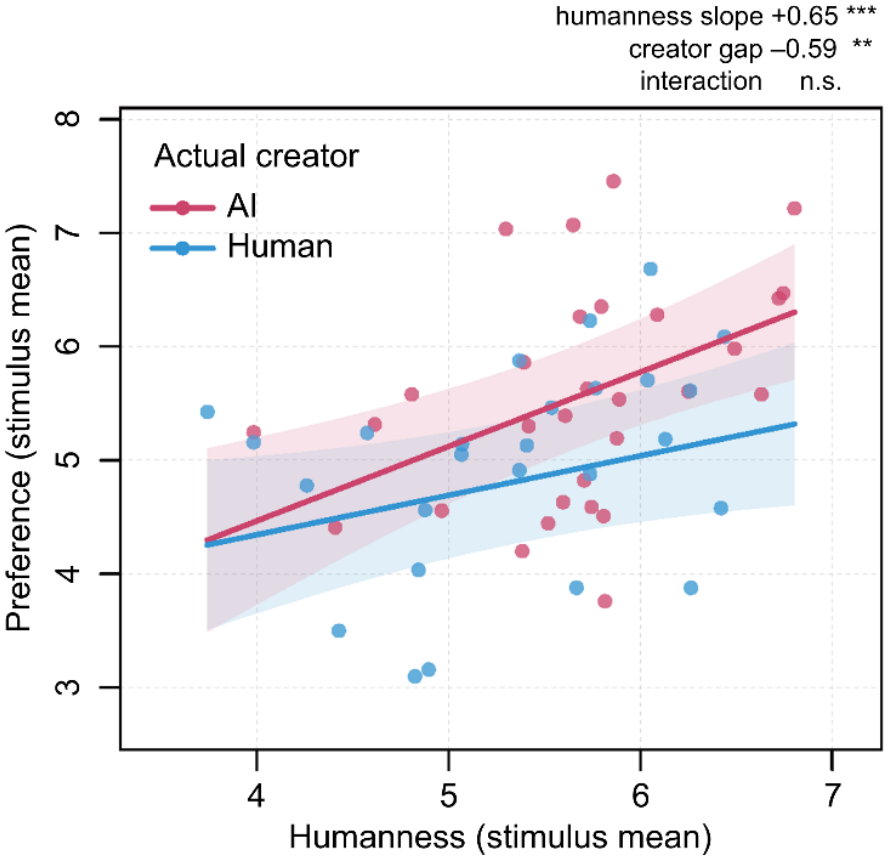
Relationship between stimulus-level perceived humanness and aesthetic preference (Experiment 2). Dots represent stimulus-wise mean ratings. Regression lines represent the Linear Mixed-Effects Modeling predictions for AI-generated (red) and human-made (blue) paintings, with shaded areas indicating 95% confidence intervals. The model showed a significant positive main effect of humanness and a significant main effect of origin (AI > Human), with no significant interaction. This indicates that while the “human touch” is cognitively valued, the AI preference premium acts as an independent, bottom-up driver of aesthetic appeal.

## DISCUSSION

The present research sought to disentangle the complex interplay between intrinsic visual features and subjective cognitive attributions in the aesthetic evaluation of AI-generated art. Our most striking finding challenges the intuitive expectation that detecting the “human touch” should naturally elicit aesthetic appreciation. Instead, Experiment 1 revealed a profound divergence between perceptual recognition and aesthetic preference: Under blind conditions, observers successfully identified genuine human-made paintings, but their aesthetic preference overwhelmingly favored AI-generated images. This dissociation indicates that the successful identification of human authorship is, on its own, insufficient to drive aesthetic appeal. Experiment 2 expanded upon this observation by matching perceived humanness between AI-generated and human-made paintings. Through LMM, we revealed that aesthetic preference is driven by two independent factors: a positive evaluation of perceived “humanness” and a distinct, bottom-up preference for AI-generated images. Crucially, the finding that the AI aesthetic advantage persisted even when the artworks were statistically matched and rendered indistinguishable in terms of subjective humanness suggests that the specific visual features used to detect AI authorship in Experiment 1 are not the direct cause of this preference. Instead, this indicates that a distinct, independent factor drives the visual appeal of AI-generated art.

### The Dual Drivers of Aesthetic Preference

The LMM results from Experiment 2 provide a fine-grained account of the aesthetic paradox of AI art. We found that stimulus-level “humanness” positively predicts aesthetic preference. This suggests that the structural irregularities, asymmetries, and idiosyncratic brushstrokes that characterize human work, which we term “perceptual frictions,” are indeed valued by observers. This aligns with the effort heuristic [6] and embodied simulation theories [14], where observers intuitively appreciate the physical labor and intentionality implied in the creative process. Furthermore, this cognitive attachment is supported by evidence that viewers explicitly attribute greater emotional depth and sensitivity to artworks when they believe the creator is human rather than AI [15].

Crucially, however, Experiment 2 demonstrated that even when perceived humanness is both matched through stimulus selection and statistically controlled, AI-generated paintings maintain a significant aesthetic advantage. While recent findings relying on forced-choice paradigms [9] leave open the possibility that AI-generated art is preferred simply because it inadvertently appears more (or less) human, our single-stimulus parametric evaluation explicitly rules out this confound. It provides evidence that the inherent appeal of AI art persists independently of subjective humanness ratings. Instead of relying on perceived human traits, we propose that AI models, which learn the statistical regularities of vast image collections, tend to produce images closer to an optimized “visual average” than human artists do.

According to processing fluency theory [10], such prototypical images are easier to process and therefore evoke a more positive aesthetic response. This visually optimized prototypicality closely mirrors the phenomenon of “AI hyperrealism” recently documented in face perception, where observers paradoxically judge AI-generated faces as more realistic and trustworthy than actual human faces [16,17]. Miller et al. [17] demonstrated that this hyperrealism is directly driven by the algorithmic tendency to produce faces that are statistically closer to human prototypes than actual faces are. In both faces and art, generative algorithms do not merely replicate human output; they extract and condense statistical regularities to create highly fluent, “supernormal” stimuli that the human visual system is evolutionarily wired to favor.

This perfectly aligns with classic evidence in facial aesthetics demonstrating that optimal attractiveness is not a strict mathematical average, but rather a “supernormal” configuration that exaggerates preferred features [18]. Just as human perception exerts directional selection for these enhanced characteristics, AI algorithms may implicitly optimize and exaggerate visual statistics to maximize aesthetic reward. Therefore, we propose a dual-process account: While observers in a top-down fashion value the perceived effort and intentionality signaled by “humanness” (reflecting the effort heuristic [6]), the human visual system is independently drawn in a bottom-up response to the processing fluency afforded by AI’s algorithmic averageness.

This dynamic provides compelling empirical evidence for recent theoretical frameworks integrating processing fluency with epistemic motivations [13]. This model, as introduced earlier, posits that aesthetic judgments emerge from the interplay between bottom-up processing dynamics and top-down directional goals that have the potential to override one another. Our results illuminate the outcome of this conflict: While top-down cognitive goals indeed assign value to human perceptual frictions, the visual appeal of AI-generated art, possibly arising from its algorithmic fluency, appears to act as an independent, dominant force that overrides these cognitive prejudices in blind visual evaluations.

### Reevaluating the “Anti-AI Bias”

These findings comprehensively reframe the widely reported “anti-AI bias” [3,7,19]. Prior literature argues that explicit knowledge or suspicion of AI authorship triggers a top-down devaluation based on a perceived lack of “soul” or effort. Our parametric analysis in Experiment 2 corroborates the mechanics of this cognitive bias: The significant positive main effect of perceived humanness implies that when an artwork is suspected to be non-human (i.e., low humanness), it suffers an aesthetic penalty. In other words, observers penalize artworks that fail to display expected human cognitive markers. This reaction is likely driven by an anthropocentric bias, where individuals defensively devalue AI art to protect the perceived exclusivity of human creativity [20].

However, the profound implication of our study is that this top-down cognitive penalty is insufficient to suppress the bottom-up visual appeal of AI art when evaluated strictly on visual merit. While prior studies heavily rely on explicit origin labels that forcefully trigger this cognitive devaluation, our blind and parametrically controlled paradigms reveal the underlying perceptual reality. The absence of a significant humanness × origin interaction in our LMM analysis suggests that AI-generated art also benefits from appearing human-made. Nonetheless, its aesthetic appeal remains higher when perceived humanness is held constant, which may reflect its optimized fluency. Therefore, the aesthetic devaluation of AI art documented in prior literature is a conceptual prejudice that can be overridden by the stimulus-driven appeal of AI-generated art in blind aesthetic evaluations.

### Limitations and Future Directions

While this two-study framework establishes a clear behavioral and parametric divergence, several limitations warrant consideration. First, although we theorize that the aesthetic advantage of AI-generated art stems from optimized processing fluency rooted in statistical averageness, our current paradigm did not directly measure fluency or empirically validate its causal relationship with aesthetic preference. Second, the specific stimulus-driven features (e.g., spatial frequency spectra, fractal dimension, or color entropy) that theoretically contribute to this “algorithmic fluency” remain unidentified. Similarly, the precise visual markers or structural irregularities that observers use to evaluate subjective “humanness” have not been isolated. Future psychophysical research integrating computational image analysis with objective measures of processing fluency is required to identify these low-level stylistic markers and directly test their impact on aesthetic evaluation. Third, our stimulus set was limited in scope. The AI-generated images were produced with only two models (DreamStudio [Stable Image Ultra] and GPT Image 1.5) and covered a limited range of genres. In particular, Ukiyo-e was excluded from Experiment 2 because the AI-generated images in this genre could not match the perceived humanness of the human-made originals. Therefore, the present findings may not extend to other generation models or to genres in which AI-generated images are insufficient in perceived humanness compared to human-made works.

Furthermore, our samples consisted of young general observers (mean ages of 22.9 and 22.6 years). Interestingly, while the aggregate data strongly supports a bottom-up preference for AI fluency, the scatter plot from Experiment 1 (Figure 3B) reveals a distinct subset of participants who both accurately identified and aesthetically preferred human-made art. We hypothesize that these individual differences may stem from varying levels of art interest or training. Experts, trained to analyze art conceptually, may place significantly higher aesthetic weight on the “meaningful deviations” and intentional rule-breaking characteristic of human art, potentially empowering the top-down cognitive system to override the intuitive preference for algorithmic fluency [21]. Investigating this expert–novice perceptual gap will be vital for understanding the future of human–AI coexistence in creative domains.

In conclusion, this research demonstrates that aesthetic preference for AI-generated art is not a monolithic phenomenon but the result of competing cognitive and perceptual forces. While human observers cognitively value the perceived effort and intentionality signaled by “humanness,” their visual systems possess an independent, powerful preference for the statistical averageness and processing fluency optimized by generative AI. As AI algorithms continue to master prototypical beauty, the unique value of human art may lie not in its immediate visual appeal but in its meaningful perceptual frictions. Ultimately, our findings suggest that while the human mind may harbor a bias against machines, the human eye is captivated by their fluency.

## Materials and Methods

The study protocols adhered to the Declaration of Helsinki’s ethical standards and received approval from the institutional review boards of both Toyohashi University of Technology (ref. 2025-28 rev.1) and the University of Minho (ref. CEICVS 052/2021). Prior to their involvement, all individuals were fully briefed on the procedures and provided written informed consent.

### Experiment 1: 2AFC Experiment

#### Participants

A total of 34 participants were recruited for the study. To ensure a diverse sample, the cohort included participants from two distinct cultural backgrounds: 20 Japanese and 14 Portuguese individuals. Two Portuguese participants reported during the recognition check that they had seen all stimuli before the experiment, including AI-generated images created for this study; because the exclusion criterion required the removal of all their trials, no data from these participants were included in the analysis. The final sample therefore consisted of 32 participants (13 females, 19 males; mean age = 22.88 years, SD = 3.06). All participants were confirmed to have normal color vision (using Ishihara plates) and had normal or corrected-to-normal visual acuity, and were naïve to the specific purposes of the experiment.

#### Stimuli

The stimulus set comprised 40 digital images, divided into 20 human-created paintings and 20 AI-generated images. These images were selected to represent four distinct artistic categories: Impressionism, Realism, Modernism, and Ukiyo-e, with five human-made and five AI-generated images per category. The human-created paintings were sourced from public domain databases, including the Art Institute of Chicago, Artvee, and the National Gallery of Art. The AI-generated images were created specifically for this study using DreamStudio (Stable Image Ultra) and GPT Image 1.5, strictly maintaining a landscape aspect ratio to match the general format of the human artworks. To ensure stylistic consistency, text prompts generally followed the structure “[Subject/Scene] in the style of [Artistic Genre]” using default generation parameters. Each text prompt specified, in order: (i) genre and period (e.g., “impressionist oil painting, 1870s impressionism”); (ii) painting technique and brushwork; (iii) surface properties of the paint (e.g., paint texture, visible canvas grain); (iv) subject and composition, or, for abstract Modernist works, compositional principles in place of a subject; (v) color palette and lighting; and (vi) overall atmosphere, ending with the medium (e.g., “oil painting on canvas”). Default generation parameters were used. Japanese participants were tested at Toyohashi University of Technology and Portuguese participants at the University of Minho. At both sites, stimuli were presented on a Display++ LCD monitor (1920 × 1080 IPS LCD with 32”; Cambridge Research Systems Ltd., Kent, UK). Images were presented at a viewing distance of 1 m, with the width of each image subtending 10° of visual angle. A comprehensive list of the selected human-made artworks, their specific original sources, and the exact text prompts used for AI generation in Experiment 1 will be made publicly available in the repository described in the Data Availability Statement.

#### Procedure

The experiment employed a 2AFC paradigm. Prior to the onset of the trials, participants underwent a three-minute dark adaptation period to standardize visual baseline conditions. For each trial, participants were presented with pairs of images displayed side-by-side on the screen. The experiment consisted of two distinct tasks. In the Identification Task, participants were instructed to select the image that appeared more likely to have been created by a human. In the Preference Task, participants were instructed to select the image that they found more aesthetically pleasing. These instructions were displayed on the screen.

To control for potential sequence effects, the order of the tasks was counterbalanced across participants (Identification first: n = 15; Preference first: n = 17 in the final sample). For the experimental trials, within each of the four artistic categories, all possible combinations of the five human-made and five AI-generated images (25 unique pairs) were presented. Each of these pairs was repeated three times, yielding 300 human–AI trials per task. In addition, all possible within-category Human–Human and AI–AI pairs (80 pairs) were presented once each as control trials, randomly interspersed among the experimental trials. These control trials were included because the aspect ratios of human-made and AI-generated paintings could not be perfectly equated and to prevent participants from inferring the “correct” answer from specific images. Control trials were excluded from the analysis because they did not involve a choice between a human-made and an AI-generated painting. Each pair remained on the screen until the participant responded. The presentation sequence of the image pairs and their spatial positioning (left or right side of the screen) were fully randomized. Throughout the experiment, participants remained blind to the actual origins of the images. After completing both tasks, participants underwent a recognition check (40 trials, one per stimulus) in which they indicated whether they had seen each artwork prior to the experiment. Trials containing any image reported as previously seen by a participant were excluded from that participant’s data.

### Experiment 2: Single-Stimulus Parametric Evaluation

#### Participants

A new cohort of 20 Japanese participants (7 females, 13 males; mean age = 22.55 years, SD = 2.80) was recruited for Experiment 2. None of these individuals had participated in Experiment 1 or the preliminary pilot study. All participants were confirmed to have normal color vision (using Ishihara plates) and normal or corrected-to-normal visual acuity, and were naïve to the experimental manipulation and the true proportion of AI-generated images.

#### Stimuli and Pilot Matching Procedure

To test whether AI-generated art is preferred independently of its perceived “humanness,” we constructed a stimulus set in which mean perceived humanness was matched between human-made and AI-generated paintings based on pilot ratings. First, a pilot study (N = 10; 1 female, 9 males; mean age = 21.40 years, SD = 0.84) was conducted to collect baseline humanness ratings on a large initial pool of 164 paintings (130 AI-generated, 34 human-made) across four genres. Each participant rated each painting once on a 10-point scale. The human-created paintings were sourced from public domain databases, including the Art Institute of Chicago, Artvee, and the National Gallery of Art. The AI-generated paintings were created using DreamStudio (Stable Image Ultra) and GPT Image 1.5. The Ukiyo-e genre was subsequently excluded from the final set because the AI-generated variants could not adequately match the high humanness scores of the human-made originals. AI-generated paintings were created using prompts with the same structure as in Experiment 1. For some images, human-made paintings depicting different subject matter were additionally provided as style references. A comprehensive list of the selected human-made artworks in Experiment 2 along with their specific original sources will be made publicly available in the repository described in the Data Availability Statement. The text prompts used in Experiment 2 were the same as those used in Experiment 1.

The humanness score of each painting was estimated as a best linear unbiased predictor (BLUP) from a linear mixed model fitted to the pilot ratings, with random intercepts for participants and paintings. All human-made paintings in the three remaining genres were retained (10 Impressionist, 6 Modernist, and 10 Realist; the number of Modernist paintings was limited by the availability of public-domain works), and 10 AI-generated paintings per genre were selected using simulated annealing, performed separately for each genre. The objective function jointly minimized (1) the difference between the mean humanness score of the selected AI paintings and that of the human-made paintings in the same genre, and (2) the deviation of the selected scores from 10 equally spaced points spanning the range of the AI candidates, under the constraint that a maximum of one AI painting per generation prompt was selected to maintain visual diversity. Before optimization, AI candidates whose scores fell outside the range of the scores of human-made paintings in the same genre, extended by one standard error of the BLUP at each end, were excluded. The final stimulus set comprised 56 paintings (30 AI-generated, 26 human-made) across three genres: Impressionism, Modernism, and Realism. The experiment was conducted at Toyohashi University of Technology. Stimuli were presented on a Display++ LCD monitor (1920 × 1080 IPS LCD with 32”; Cambridge Research Systems Ltd., Kent, UK) at a viewing distance of 1 m, with the width of each image subtending 10° of visual angle.

#### Procedure

Experiment 2 used a single-stimulus evaluation paradigm to prevent forced comparative biases. Participants completed three distinct blocks in a self-paced manner. In the Humanness Rating Block, participants viewed each image individually and rated it on a 10-point scale in response to the question, *“How much does this image look like it was made by a human?”* Each of the 56 stimuli was repeated three times in random order, totaling 168 trials. In the Preference Rating Block, participants rated each image on a 10-point scale in response to the question, “*How much do you prefer this painting?*” (168 trials). These instructions were displayed on the screen. Each image remained on the screen until the participant responded.

The order of the Humanness and Preference blocks was fully counterbalanced across participants. After completing the evaluation blocks, participants underwent a Recognition Check Block (56 trials, one per stimulus), in which they were asked to indicate if they had seen any of the specific artworks prior to the experiment. Stimuli reported as previously seen by a participant were excluded from that participant’s data for both rating tasks to eliminate effects of prior exposure. The session concluded with a brief post-experiment questionnaire.

### Statistical Analysis

For Experiment 1, data were analyzed using a GLMM with a binomial distribution and a logit link function. Unlike a standard binomial analysis, which assumes all observations are independent, a GLMM appropriately accounts for the repeated-measures structure of our design. By incorporating random effects, it prevents inflated Type I errors caused by pseudo-replication and allows our findings to generalize beyond the specific sample of participants and stimuli. The choice of a human-made painting (1 or 0) served as the dependent variable, with *Task* (Identification vs. Preference), *Order* (Identification first vs. Preference first), and their interaction as fixed effects. Task-wise probabilities and the task contrast were estimated as marginal means averaged over task order. This allowed a direct comparison of the probability of selecting human-made art between the two tasks while controlling for individual differences and for the specific human-made and AI-generated paintings in each pair.

Specifically, the model was formulated as follows:

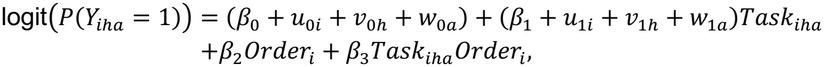

where *P*(*Y*_*iha*_ = 1) represents the probability of participant *i* selecting the human-made painting *h* when it was paired with the AI-generated painting *a*; β_0_ is the intercept, β_1_ and β_2_ are the fixed effects of *Task* and *Order*, respectively, and β_3_ is their interaction; and *u*_0*i*_ and *u*_1*i*_ are the random intercept and random slope of Task for each participant, *v*_0*h*_ and *v*_1*h*_ those for each human-made painting, and *w*_0*a*_ and *w*_1*a*_ those for each AI-generated painting. For tests against chance and post hoc comparisons, *p* values were adjusted using the Holm method within each family of tests. To examine cultural differences, an additional GLMM included Task, Nationality (Japanese vs. Portuguese), and their interaction as fixed effects, with the same random-effects structure as above.

For Experiment 2, LMMs with Gaussian errors were fitted to trial-level ratings (1−10). First, to test whether perceived humanness was matched across origins, an LMM was fitted to the humanness ratings with actual origin (AI vs. Human) and genre as fixed effects. The model included random intercepts for participants and stimuli, and random slopes for origin by participant. Second, to isolate the distinct contributions of perceived humanness and actual origin to aesthetic appeal, preference ratings were analyzed using an LMM. The model included stimulus-level humanness (averaged across participants and grand-mean centered), actual origin, and their interaction as fixed effects, controlling for artistic genre. Random intercepts for participants and stimuli, along with random slopes for origin by participant, were also included. Formally, this LMM was defined as follows:

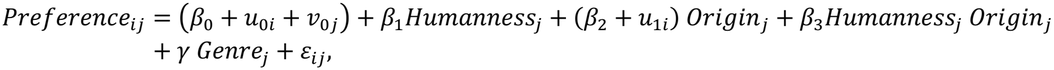

where *preference*_*ij*_ is the aesthetic rating given by participant *i* to stimulus *j*. β_0_ is the intercept, β_1_ and β_2_ are the fixed effects of stimulus-level humanness (mean-centered) and actual origin (AI = 0, Human = 1), respectively, β_3_ is their interaction, and γ is the vector of fixed effects for artistic genre (reference: Impressionism). Random effects include *u*_0*i*_ (participant intercept), *u*_1*i*_ (participant slope for origin), and *v*_*0j*_ (stimulus intercept), with *ε*_*ij*_ representing the residual error. Block order effects were examined by computing participant-level indices and comparing them using Welch’s t-tests with Holm corrections.

All statistical analyses were performed in R (version 4.4.3). Generalized and linear mixed models were fitted using the lme4 package (version 1.1-35.5), with LMMs estimated by restricted maximum likelihood; the GLMMs (Experiment 1) used a binomial distribution with a logit link, and the LMMs (Experiment 2) assumed Gaussian residuals. Degrees of freedom and p values for fixed effects in the linear mixed models were obtained using Satterthwaite’s approximation implemented in the lmerTest package (version 3.1-3). Estimated marginal means, contrasts, and tests against chance were computed using the emmeans package (version 1.10.5), and model residuals were examined using the DHARMa package (version 0.4.7). Stimulus selection for Experiment 2 was implemented in Python (version 3.14).

## Acknowledgments

This work was supported by JSPS KAKENHI Grant Number 25H01141 to SN at Toyohashi University of Technology, and by the Portuguese Foundation for Science and Technology (FCT) in the framework of the Strategic Funding UID/04650/2025 (https://doi.org/10.54499/UID/04650/2025) to the Physics Center of Minho and Porto Universities.

## Notes

**Competing Interest Statement:** We have no conflicts of interest to disclose.

**Data Availability Statement:** The datasets and code supporting the findings of this study, together with the list of human-made artworks and their original sources and the text prompts used for AI image generation, will be made publicly available in an appropriate repository upon acceptance of the manuscript.

### Competing Interest Statement

The authors have declared no competing interest.

